# Patient-specific prediction of glioblastoma recurrence networks with a variational graph autoencoder

**DOI:** 10.64898/2026.12.11.773291

**Authors:** Michael Sun, Ece D. Gamsiz Uzun, Sean E. Lawler, Alper Uzun

**Affiliations:** Center for Computational Molecular Biology (CCMB), Brown University, Providence, RI 02903; Center for Clinical Cancer Informatics and Data Science, Legorreta Cancer Center, Brown University, Providence, USA; Department of Pathology and Laboratory Medicine, Warren Alpert Medical School of Brown University, Providence, RI 02903, USA; Department of Pathology and Laboratory Medicine, Rhode Island Hospital, Providence, RI 02903, USA; Legorreta Cancer Center, Brown University, Providence, RI 02912, USA

**Author notes:** **Corresponding Authors** Alper Uzun, Sean E. Lawler.

**Keywords:** patient-specific prediction, variational graph autoencoder, recurrent glioblastoma, emergent hubs, network propagation, recurrence-specificity, cohort-prior memorization, protein-protein interaction networks, longitudinal cancer networks

## Abstract

Glioblastoma (GBM) protein-protein interaction networks undergo many biological changes in the transition from primary tumor to recurrence. Predicting the recurrence protein-protein interaction network from a patient’s primary tumor network has not, to our knowledge, been formally introduced as a graph reconstruction task. We report a variational graph autoencoder (VGAE) that reconstructs a patient’s full recurrence network as an adjacency matrix from bulk RNA-seq data of the primary tumor. Training, validation and testing sets were constructed from a cohort of 75 paired IDH-wildtype GBM samples from the GLASS consortium and TCGA. Our model achieves a cross-validated edge-level AUROC of 0.957, recovering Louvain communities with NMI = 0.75 (vs. 0.09 for a random null). We classified predicted recurrence hubs into persistent and emergent hubs, defined as hubs also central at primary and newly central at recurrence, respectively. The model recovers emergent hubs above chance (29.9% at K = 10, 5.9-fold enrichment over null, z = 19.2) and generalizes to held-out genes and patients. Unique hits uncovered by our VGAE are twice as likely to be recurrence specific as a Personalized PageRank benchmark. A full-cohort analysis on prediction outputs reveals fibronectin biology (FN1) as an emergent hub target, correctly predicted in 8% of patients. Other emergent pathways in the predicted networks included targets being investigated in both ongoing and completed GBM clinical trials.

## 1 Introduction

Glioblastoma (GBM) is one the most common and deadly primary brain malignancies in adults, with a median survival of approximately 15 months with standard care and a five-year relative survival of 7%^1,2^. Maximal safe resection followed by concurrent temozolomide and radiation remains the standard of care nearly two decades after it was introduced^2,3^. Despite treatment, most tumors will recur, with no second-line therapy showing consistent survival benefit in patients with recurrent disease^3^.

Recurrent GBM has been shown to be biologically distinct from the primary tumor. Longitudinal multi-omic profiling of matched pairs has reported a partial mesenchymal shift in a subset of recurrences and a transition linked to radioresistance accompanied by a remodeling of the tumor immune microenvironment. A subset of these recurrent tumors also develops a temozolomide-induced hypermutation^4–6^. Evolutionary history analyses done on primary-recurrence pairs have shown that recurrent tumors regrew from multiple genetic subclones from the primary tumors, while other studies suggest a model of divergent glioblastoma recurrence from clones that branched off earlier in tumor development^6,7,8^. The biology of recurrence can therefore be described by a persistent core throughout treatment, with new features that emerge in response to therapy.

Protein-protein interaction (PPI) networks offer a useful representation to address this question. Network topology captures functional relationships between proteins that gene expression values alone cannot. Measures like node centrality can identify hub genes, which are enriched for essential genes; cancer-related proteins also tend to be highly connected^9,10^. When applied to this context in particular, the question becomes determining which genes initially peripheral at diagnosis become topologically central at recurrence, and which central genes stay central. This task of decomposing networks into persistent and emergent hubs has not been systematically addressed. Existing computational approaches studying GBM recurrence focus on adjacent but different questions. Shim et al. developed a neural-network model to predict recurrence outcomes with radiomic data^11^. Patricoski-Chavez et al. developed a multimodal classifier integrating clinical, mutation, and expression data to infer early versus late recurrence^12^. Qiu et al. developed NECARE, a PPI-based method that predicts cancer-associated gene interactions^13^. To our knowledge, no existing method reconstructs patient-specific recurrence protein-protein interaction networks from the primary tumor.

Variational graph autoencoders (VGAEs) provide one candidate approach to model this problem. VGAEs learn a low-dimensional probabilistic representation of graph topology and decode it into predicted edges. Additionally, graph attention layers (GAT), one of the building blocks of the VGAE architecture, adds an inductive bias to learn which interactions are most important^14,15^. Variants of this architecture have been applied to graph representation learning, such as node clustering, classification and link prediction^16^, though their applications in within-patient predictions have not been studied. Simpler alternatives also exist. Network propagation methods like Personalized PageRank and heat diffusion seed candidate hubs from primary expression and propagate scores along network topology^17–19^. Similarly, a random forest trained on per-patient topology features^20^ may achieve competitive cross-validated recovery by exploiting the cohort frequency of certain recurrence hubs, though this is a common pitfall of these types of predictive methods known as cohort-prior memorization. Another commonly encountered pitfall is simply recapturing generic tumor biology rather than patient-specific rewiring. To show that predictions are genuinely patient-specific, a model should therefore outperform a cohort-frequency baseline that assigns every patient the most common recurrence hubs, evaluated on held-out patients, and recover canonical tumor biology hubs.

Here we report a framework for patient-specific emergent hub prediction at GBM recurrence, evaluated on bulk RNA sequencing data from 75 matched primary-recurrence IDH-wildtype pairs. The framework formalizes this prediction task, applies a VGAE to predict the protein interaction network at recurrence, and identifies persistent and emergent network hubs at recurrence from the set of paired samples. We benchmark our VGAE against five alternative methods (Personalized PageRank, Heat Diffusion, a Random Forest classifier on topology features, top expression, and differential expression), apply two complementary generalization tests across held-out genes and held-out patients, and introduce a recurrence-specificity test that compares each method’s pathway hits against a primary-tumor hub gene set. We found that our VGAE generalizes to held-out genes and patients while comparable models collapse these tests, and that emergent hub recovery is feasible, occurring at above chance probability. Upon further analysis, VGAE-unique pathway hits were substantially enriched for recurrence-specific biology such as apoptosis resistance, cell migration and dysregulated tumor-suppressor signaling, while comparable methods mostly recapture generic primary-tumor hub biology.

## 2 Methods

### 2.1 Cohort and data

We assembled a cohort of 75 matched primary-recurrence IDH-wildtype GBM pairs (71 from the GLASS Consortium and 4 from TCGA-GBM)^6,21,22^. For each patient we collected bulk RNA-seq data from both primary (TP) and first-recurrence (R1) samples as well as any relevant clinical metadata. Inclusion criteria included paired RNA-seq at both timepoints and confirmed IDH-wildtype status. IDH-mutant cases and cases with an unknown IDH status were excluded. Transcriptional subtypes (Classical, Mesenchymal, Proneural) were assigned according to the three-subtype refinement of Verhaak’s signatures by Wang et al. 2017^4^. Table 1 provides a summary of the cohort demographics, molecular features, and prior therapy.

**Table 1.** Cohort characteristics (n = 75)

| **Characteristic** | **Value** |
|---|---|
| **Demographics** |  |
| Age at initial diagnosis, median (IQR), years | 55.0 (48.0–66.0) |
| Sex — Male | 48 (64.0%) |
| Sex — Female | 27 (36.0%) |
| Source cohort — GLASS | 71 (94.7%) |
| Source cohort — TCGA | 4 (5.3%) |
| **Histology and grade (TP)** |  |
| Histology — Glioblastoma | 72 (96.0%) |
| Histology — Astrocytoma | 2 (2.7%) |
| Histology — Oligoastrocytoma | 1 (1.3%) |
| WHO grade — IV | 72 (96.0%) |
| WHO grade — III | 3 (4.0%) |
| **Molecular markers** |  |
| IDH — IDH wildtype | 75 (100.0%) |
| 1p/19q — noncodel | 70 (93.3%) |
| 1p/19q — Unknown | 5 (6.7%) |
| MGMT — Unknown | 32 (42.7%) |
| MGMT — Unmethylated | 24 (32.0%) |
| MGMT — Methylated | 19 (25.3%) |
| Combined IDH/codel subtype — IDHwt | 75 (100.0%) |
| **Surgical course** |  |
| Number of surgeries, median (range) | 2 (1–2) |
| TP→R1 surgical interval, median (IQR), months | 10.5 (7.0–16.0) |
| Extent of resection (TP) — Unknown | 46 (61.3%) |
| Extent of resection (TP) — Gross total | 18 (24.0%) |
| Extent of resection (TP) — Subtotal | 11 (14.7%) |
| Extent of resection (R1) — Unknown | 48 (64.0%) |
| Extent of resection (R1) — Gross total | 14 (18.7%) |
| Extent of resection (R1) — Subtotal | 13 (17.3%) |
| **Outcomes** |  |
| Overall survival, median (IQR), months | 21.0 (15.5–26.5) |
| **Transcriptional subtype** |  |
| Subtype at TP — Classical | 63 (84.0%) |
| Subtype at TP — Mesenchymal | 12 (16.0%) |
| Subtype at R1 — Classical | 60 (80.0%) |
| Subtype at R1 — Mesenchymal | 15 (20.0%) |
| Subtype switchers (TP ≠ R1) | 17 (22.7%) |

### 2.2 Per-patient graph construction

Per-patient PPI graphs were constructed from each sample’s bulk RNA-seq output seeded over a global protein interactome (Figure 1a). The STRING interactome was used for this, restricted to only high confidence interactions with a combined_score ≥ 700^23^. We filtered out interactions containing pseudogenes, non-coding RNAs and ribosomal proteins. Expression values were then log1p-transformed and standardized within each sample using a z-score across all genes. For each sample, we then determined a unique seed gene set composed of top z-scored genes from the sample-specific DEG analysis. A PPI network was subsequently constructed by propagating this seed set over the STRING scaffold using Personalized PageRank (networkx.pagerank, α = 0.01). The top 40 highest-scoring non-see nodes were added to the seed set^17,18^. Something to note is that this PPR step is distinct from the PPR baseline, which uses α = 0.85 on the patient’s primary-tumor graph rather than α = 0.01 on the global STRING scaffold. The graph was further augmented with at most one Reactome pathway peer per pathway represented in the seed set^24^, candidates with high primary-tumor expression (logFC > 1.5, up to 30 genes), and 20 random non-seed decoy nodes. We imposed an arbitrary graph size cap of 150 nodes at which construction stopped, and final per-sample graphs contained ≤ 150 nodes. Each node contained its timepoint expression z-score as a feature. This construction algorithm was applied over all samples, both TP and R1. Constructed graphs were decomposed into node and edge sets (node attributes: gene symbol and expression z-score; edge attributes: STRING confidence score) and stored in a MySQL database keyed by patient ID and timepoint, from which they were retrieved on-demand during training, validation, and evaluation.

**Figure 1.**
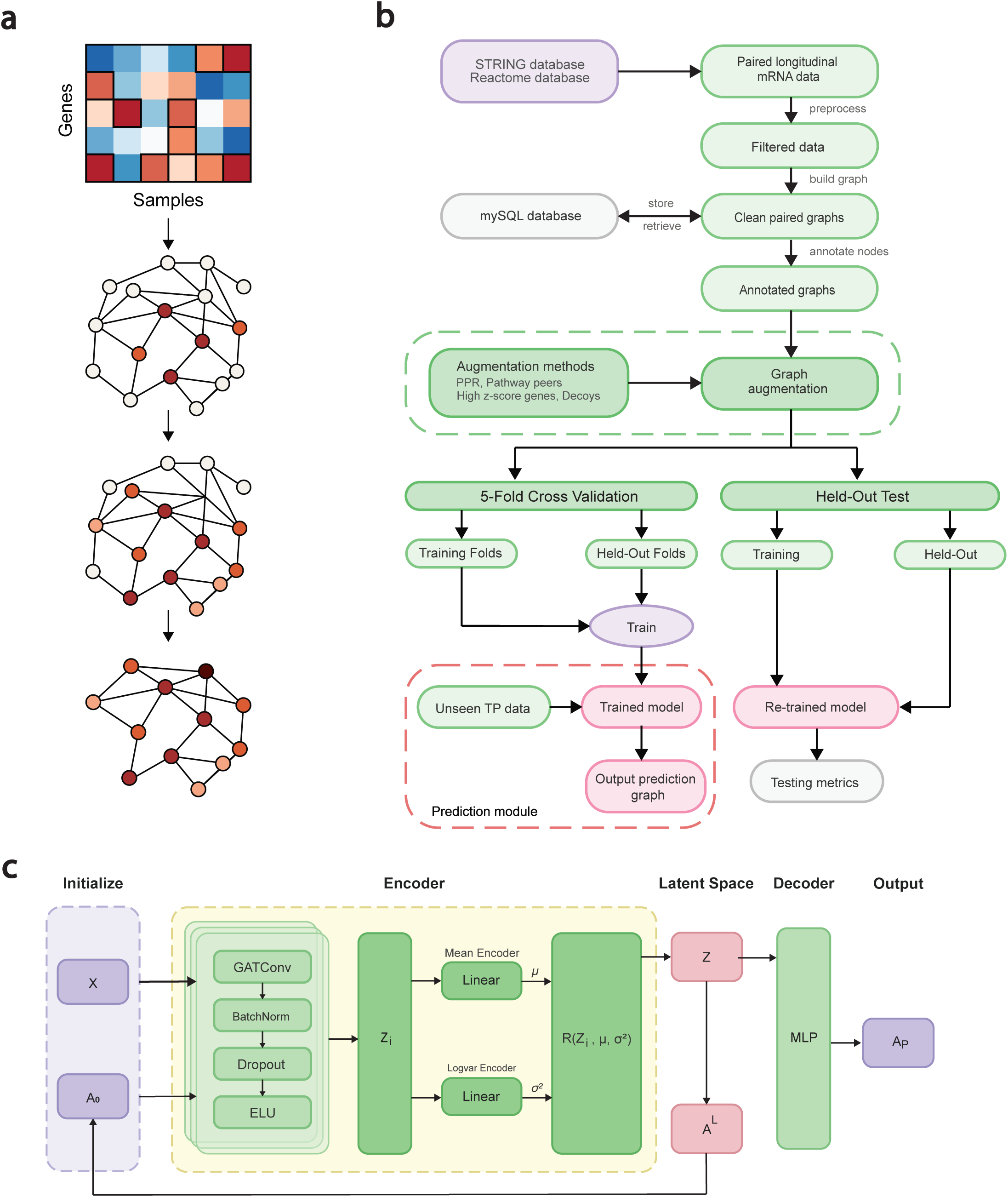
Pipeline and VGAE architecture for patient-specific recurrence-network prediction. (a) Representation of data and graph creation algorithm. Gene expression data is used to construct paired primary-tumor and recurrence protein-protein interaction networks. (b) Overall pipeline from paired expression data to graph construction, model training and evaluation, and prediction of recurrence networks from held-out primary tumor expression data. (c) VGAE architecture. A graph attention encoder maps the primary tumor network to a latent distribution. The MLP decoder then reconstructs the predicted recurrence adjacency matrix.

### 2.3 VGAE architecture

The model is a variational graph autoencoder (VGAE) with a graph attention encoder and a multi-layer perceptron edge decoder, adapted from Zhang et al.^14–16^ The encoder is a six-layer GAT stack with hidden dimensions [512, 512, 256, 256, 128, 128], four attention heads per layer with head outputs averaged. The output of each GAT layer is batch normalized, regularized with drop p = 0.4, and passed through ELU activation. The node embeddings from the final GAT layer is projected by two parallel linear heads to the mean μ and log-variance log σ² of a 128-dimensional Gaussian latent distribution. The full configuration is listed in Supplementary Table ST1. Latent samples were sampled with the reparameterization trick, z = μ + ε ⊙ exp(½ log σ²) where ε ∼ N(0, I). The decoder reconstructs the adjacency matrix by applying a multilayer perceptron (MLP) to every pair of nodes. For each node pair (i, j), the latent embeddings z_i and z_j are concatenated into a single vector that is passed through the MLP composed of two hidden layers of 128 units, each followed by a RELU activation, and a final linear layer with a single output. We observed that the standard VGAE formulation, which reconstructs edges via the sigmoid of an inner product^14^, produced networks with substantially inflated edge density compared to target networks, which justified our replacement with the MLP decoder. This resulted in generated edge probability distributions with sharper bimodal separation, better matching the density and structure of target recurrence networks.

### 2.4 Training

We developed a two-part loss function to train and evaluate model performance during training. The first part is a binary cross-entropy reconstruction loss, scored using true edges and a sampled set of unconnected node pairs. The second term is a KL-divergence regularizer to keep each node’s latent distribution close to N(0, I)^14,25^. This term was weighted at 0.01 with a 20-epoch linear warm-up. We trained for 150 epochs per fold with the Adam optimizer (lr = 1e-3, weight_decay = 1e-4)^26^, which gradually lowered the learning rate to 1e-5 according to a cosine schedule (Supplementary Table ST1). Edges in the prediction were kept if its probability exceeded 0.90, a threshold selected to approximate the median edge density of target R1 networks and fixed across all folds. All headline metrics are reported as mean ± SD across the five folds.

### 2.5 Cross-validation

The 75 patients in the overall cohort were partitioned into five folds (KFold, shuffled, random_state = 42), with 60 patients used for training and 15 held out per fold, with no patient appearing in both the training and validation set of any given fold. Per fold metrics and the average across all five folds are reported in **Supplementary Figure 1**.

### 2.6 Evaluation metrics

We evaluated the model at three different levels. (i) *Edge-level binary classification.* Each edge in the predicted R1 network was compared with the true R edges (restricted to STRING interactions). This task was scored by F1, AUROC, and average precision. (ii) *Gene-level centrality.* For each patient, we computed degree, betweenness, and closeness centrality for every gene in the predicted and true R1 networks. A composite metric was then computed by min-max normalizing each of the three measures and taking the average for each gene. To look at cohort-level correlations, we averaged each gene’s centrality across all patients and then correlated those averages. (iii) *Hubs*. We wanted to see if our model could find hubs that are newly formed at recurrence, which are ones present in the R1 network but not in the TP network for a given patient. To do this, we ranked all candidate genes by predicted score, removing any genes already in the patient’s top-K TP hubs, and took the top K of the remaining genes. This prevents one of the failure modes described earlier, in which a model simply re-predicts hubs already present in the TP. Recovery is the fraction of the patient’s emergent hubs found in this list. We report K = 10 as the primary metric and K = 5, 15, 20, 25, and 30 as robustness checks.

### 2.7 Baselines

We compared VGAE against three benchmark methods: Personalized PageRank, Heat Diffusion, a Random Forest classifier on topology features. We also included four trivial methods: a persistence baseline model, a random null and two simple expression baselines (i) *A persistence baseline* returns the primary tumor network unchanged as the predicted recurrence network. By design, this baseline recovers 0% of emergent hubs at any K. (ii) *A random null* was created by drawing K genes without replacement from each patient’s predicted gene set. Recovery was computed against the patient’s emergent hubs (new hubs at recurrence), and averaged across all patients in the cohort. This process was repeated 10,000 times (seed = 42, offset for each K) to build a null distribution. (iii) *Two simple expression baselines* were evaluated. Top expression was calculated by taking the top K of genes ranked by primary expression z-score. Differential expression as calculated by taking the top K of genes ranked by primary-vs-cohort differential. (iv) *Personalized PageRank* was run on each patient’s primary-tumor network, starting the random walk from genes in proportion to their expression z-scores (α = 0.85, column-stochastic normalization)^17,18^. This differs from the PageRank step used to build the networks described in Section 2.2, which runs on the global STRING network with α = 0.01. (v) *A heat diffusion* method was implemented by propagating the expression signal of every genes in the primary tumor across the primary tumor network using a random-walk propagation (α = 0.5, row-stochastic normalization, solved as x = (I − α·D⁻¹A)⁻¹·(1 − α)·s with scipy.sparse.linalg.spsolve)^19^. (vi) *A Random Forest classifier* was trained to predict whether a gene becomes an emergent hub, using features such as degree, betweenness, clustering coefficient, and PageRank from the primary tumor network. Because this classifier learns a cohort-wide pattern rather than making patient-specific predictions, it serves as a reference for how a cohort-prior only based method performs^20^. All methods (VGAE and baselines) were evaluated based on the recovery metric defined in Section 2.6 to prevent re-recovering TP hubs and ensure cross-method comparability.

### 2.8 Generalization tests

To determine the generalizability of our benchmark methods, we conducted two tests. In our first test, each patient’s gene set was randomly partitioned into 70% training and 30% held-out across 5 random splits (seed = 42). Scores were computed on the training partition, then evaluated on the held-out genes by AUROC at K ∈ {5, 10, 15, 20}, using a binary label determined by a gene’s presence in a given patient’s emergent hub set. We conducted a similar test at the patient-level as well. The cohort was stratified into a training set of 57 patients and test set consisting of 18 patients (seed = 42). VGAE was retrained from scratch on the 57-patient training set and evaluated on the held-out 18 for edge-level metrics (F1, AUROC, AP), centrality correlation, and emergent hub recovery.

### 2.9 Method-unique pathway enrichment, recurrence-specificity, and thematic distribution

To examine what biology is captured by one method but missed by another, we compared methods in pairs, mainly VGAE vs. Personalized PageRank. For each method, we built a “method-unique” gene set, defined by genes appearing in a method’s top 10 for at least 3 patients, but not above that threshold in the comparator method. We ran a pathway enrichment analysis on each method-unique set using the Enrichr^27^ procedure described in Section 2.12 (Supplementary Table ST2). We then applied the following tests on the resulting significant pathways (BH-adjusted p < 0.05).

#### Thematic distribution test

We assigned each significant pathways one of nine biological themes by keyword classification (immune / cytokine, ECM / adhesion, proteasome / ubiquitin, chaperone / stress, cell cycle / mitosis, apoptosis / cell death, transcription / signaling, RNA processing / splicing, other / non-specific). We built a 9 × 2 contingency table (theme × method-unique set), which we tested for overall thematic difference using a chi-squared, reporting overall effect size with Cramér’s V. To test which individual themes differed, we ran Fisher’s exact test for each theme and corrected for the nine comparisons with Benjamini-Hochberg^28^.

#### Recurrence-specificity test

We defined a “TP-hub gene set” as genes appearing in the top 10 by composite centrality of the TP network in ≥ 3 patients (n = 38; Supplementary Table ST3). Enrichr was run on the TP-hub set using the procedure described in Section 2.12 to identify pathways significantly enriched in TP network hubs. Each method-unique set’s significant pathways was labeled as either “generic” if it was also significantly enriched in the TP-hub set, indicating primary tumor biology recapture or “recurrence-specific” if not. A 2 × 2 Fisher’s exact test on the contingency (method × specificity) compared the proportion of recurrence-specific pathways between methods.

### 2.10 Hub classification

For each patient, TP and R1 network hubs were defined as the top 10 genes by composite centrality in that timepoint’s network. A hub present at both timepoints was labeled “persistent” for that patient, while a hub appearing only at R1 was labeled as “emergent”. To summarize each gene across the cohort, we looked at every patient in which it was a hub and calculated how often it was emergent vs. persistent. Genes emergent in at least 70% of these cases were labeled predominantly emergent, while genes persistent in at least 70% of cases were labeled predominantly persistent, and the remainder mixed, considering only genes that were hubs in at least 8 patients.

### 2.11 Subtype-specific analysis

Each patient sample is assigned a transcriptional-subtype in the GLASS metadata according to the three subtype signatures of Wang et al. 2017^4^. For this analysis we defined a patient as subtype “stable” if the TP transcriptional subtype is the same as the R1 subtype. Conversely, a “switcher” is a patient whose subtype switches from TP to R1. (TP subtype ≠ R1 subtype). We compared per-patient centrality correlations between stable patients and switchers with Welch’s t-test. To determine whether individual emergent hub genes were associated with particular subtypes, we used Fisher’s exact test on a contingency table of subtype × hub presence. Significance is marked as p < 0.05 (*), p < 0.01 (**), and p < 0.001 (***).

### 2.12 Pathway enrichment

Pathway enrichment of the predominantly emergent hubs was computed using Enrichr’s hypergeometric test against six libraries: GO Biological Process, GO Cellular Component, Reactome 2022, WikiPathways 2024, and KEGG 2021^24,27,29–31^. The background gene set was created by taking the union of all genes in any patient’s TP network. Reported pathways are those significant at Benjamini-Hochberg-adjusted p < 0.05. For the figures, we manually removed redundant or uninformative pathways, though the complete, unfiltered results are contained in Supplementary Table ST2. We ran the same analysis on the persistent hubs for comparison.

### 2.13 Network-level structural metrics

To compare the VGAE-predicted network with the target R1 network, we used three scales: module recovery, edge-level within-pathway connectivity, and cohort-level degree centrality (Figure 3). These are descriptive measures as opposed to benchmarks. Additionally, they require fully predicted graphs, so these measures were only applied to the persistence baseline and VGAE-predicted network. For the baseline, these metrics were computed using Louvain communities and degree centrality from the TP network, though edge F1 was not computed because the shared gene set contained too few gained edges.

i. **Module recovery.** For each patient, we ran Louvain community detection^32^ on the target VGAE-predicted and true R1 networks for each patient, restricted to the gene set common to both graphs. We compared the two sets of communities with the Adjusted Rand Index (ARI) and Normalized Mutual Information (NMI)^33^ compared per patient as the main reported metric. We also averaged these results across the cohort. As a null, we randomly shuffled the community labels.
ii. **Per-pathway within-pathway edge F1.** We define five gene groups: persistent inflammation (NFKB1, CD4, TGFB1, IFNG), ubiquitin-proteasome (PSMD7, PSMA4, RBX1, SKP1, UBA52), ECM remodeling (COL1A1, MMP2, VCL), chaperone / stress (HSPA8, HSP90AB1, HSP90AA1), and mRNA splicing (SNRPD3, PRPF19). For each patient and each gene group, we took all gene pairs within the group and computed the F1 score of predicted vs. true edges between those pairs. Pathways that had no within-group edges in a given patient’s networks were excluded.
iii. **Cohort centrality preservation.** For each gene present in both predicted and target networks for at least 3 patients, we averaged its predicted degree centrality and its true degree centrality across those patients. Pearson correlation between the two averages, with the number of genes and the p-value are reported.

### 2.14 Draggability analysis

We identified translational candidates by screening the genes that VGAE correctly predicted as emergent hubs for genes with clinical-stage drugs. To build this set, we filtered for all genes appearing in the top-10 of VGAE predicted genes that were also an observed emergent hub in the target recurrent network for at least 3 of 75 patients across the cohort but not in the PPR top-10. Candidates (n=14) were retained and ranked by the number of correct predictions (Supplementary Table ST4). We developed a list of potential drug–gene interactions from DGIdb^34^, and direct investigational agents were recorded from ChEMBL’s curated mechanism-of-action database^35^, along with their highest clinical trial phase. We queried ClinicalTrials.gov for any glioma trials active or closed for each agent. Agents that didn’t act through direct mechanisms were added through literature review, along with trial outcomes and CNS-penetration evidence.

## 3 Results

### 3.1 Cohort and study design

The final assembled cohort consisted of 75 IDH-wildtype GBM patients with matched primary (TP) and first-recurrence (R1) bulk RNA-seq (Table 1). Median age at diagnosis was 55 years (IQR 48–64), while 47 patients were male and 28 female. Approximately 80% of patients received temozolomide and 89% radiotherapy. The time to recurrence had a median of 10.5 months (IQR 7.0 - 16.0), while median overall survival was 21.0 months (IQR 15.5–26.5). By the Wang et al. 2017 subtype classification^4^, 17 patients (22.7%) were classified as subtype switchers while the remaining 58 (77.3%) were subtype stable.

### 3.2 Benchmark and generalization tests establish methodological foundation

#### Edge-level prediction

VGAE’s pooled cross-validated AUROC was 0.96 (Figure 2a), and its average precision was 0.618 against a positive-class prevalence of 0.081 (Figure 2b; per-fold curves in Supplementary Figure 2a,b,c).

**Figure 2.**
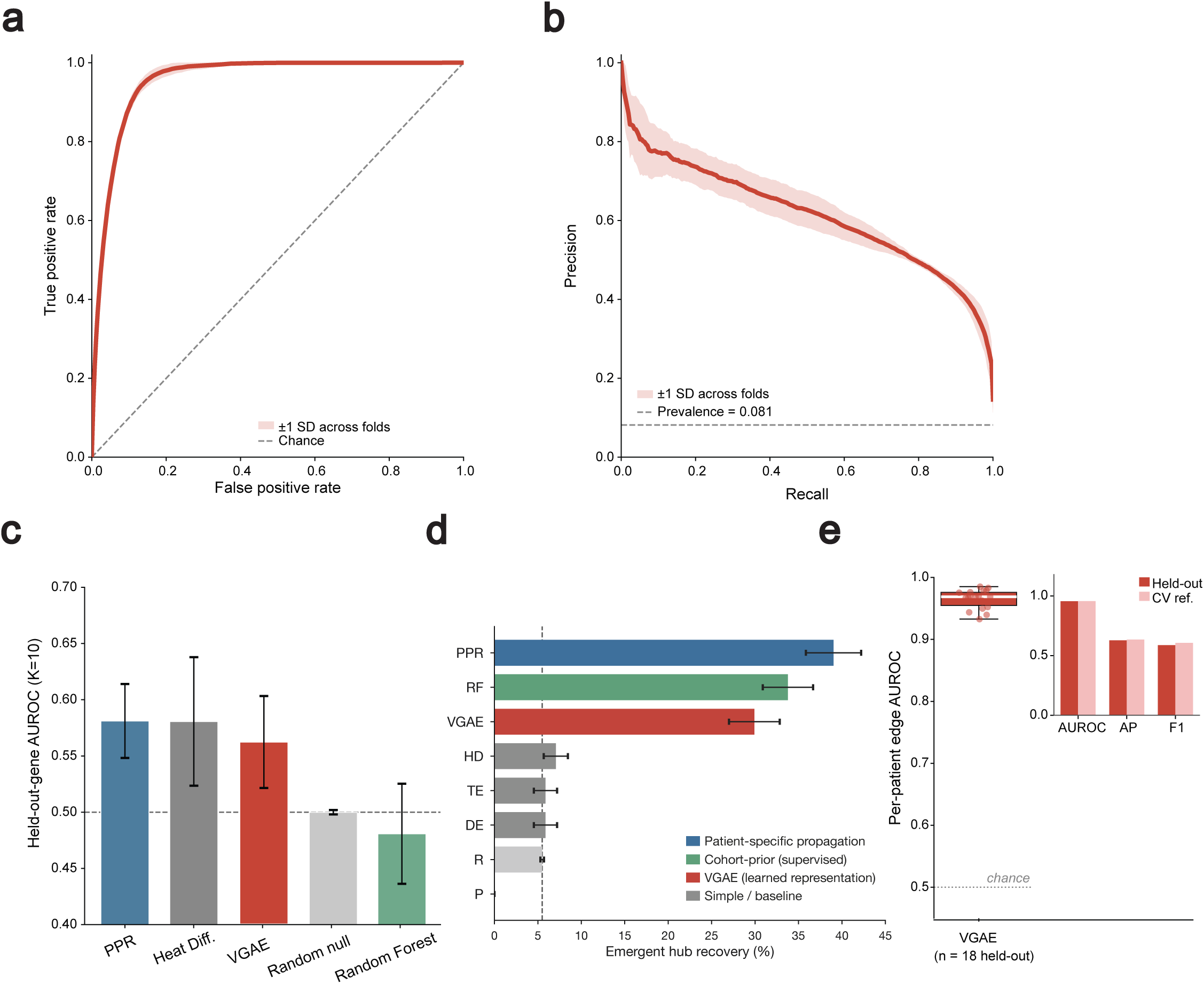
VGAE edge-level performance, emergent hub recovery, and generalization. (a) ROC and (b) precision–recall curves for cross-validated edge prediction (n = 75 patients; shading, ±1 SD across folds). The dashed lines mark chance (a) and positive-class prevalence (b). (c) Held-out-gene AUROC for emergent hub prediction at K = 10 (mean ± SD across five gene partitions); the dashed line marks chance. (d) Cross-validated emergent hub recovery at K = 10 for each method. The dashed line marks the random null. PPR, Personalized PageRank; RF, Random Forest; TE, top expression; DE, differential expression; HD, Heat Diffusion; R, random null; P, persistence. (e) Per-patient edge AUROC for 18 held-out patients. The dotted line marks chance. Inset: held-out vs. cross-validated AUROC, average precision, and F1.

#### Emergent hub recovery

Comparing against our benchmark suite on the emergent hub recovery task at K = 10, Personalized PageRank achieved the highest recovery at 39.0%, followed by Random Forest at 33.8%, VGAE at 29.9%, and the simple expression baselines at 5.9%; Heat Diffusion recovered 7.1%; the random null was 5.5%; persistence was 0% by construction (Figure 2d; per-fold values in Supplementary Table ST5). VGAE’s recovery without TP top-K exclusion was 14.3%. The competitive performance by the Random Forest baseline is worth noting. A cohort-level classifier primarily exploits the cohort-frequency prior over which genes are usually central at R1, not learned patient-specific predictions. The generalization tests described in Section 2.8 were designed to detect this failure mode.

#### Generalization to held-out genes and patients

On held-out genes at K = 10 (5 random splits; Figure 2c; Supplementary Figure 5), AUROC was 0.581 ± 0.033 for Personalized PageRank, 0.581 ± 0.057 for Heat Diffusion, and 0.562 ± 0.041 for VGAE, all above chance. Random Forest was at chance (0.481 ± 0.044). The pattern held across all K ∈ {5, 10, 15, 20}. VGAE, PPR, and Heat Diffusion stayed above 0.5 (VGAE range 0.518–0.605), while Random Forest stayed at or below 0.5. The persistence baseline was below chance at every K (0.409 at K = 10).

#### Held-out-patient analysis

VGAE retrained on 57 patients and evaluated on the 18 held-out patients achieved per-patient edge AUROC with median 0.969 (IQR ∼0.96–0.97, range 0.93 - 0.98; Figure 2e). Aggregate held-out metrics matched cross-validated reference values within run-to-run noise (AUROC 0.96 vs CV 0.96, AP 0.63 vs 0.63, F1 0.59 vs 0.61; Figure 2e inset). VGAE generalizes both to held-out genes (AUROC 0.518–0.605, across K) and to held-out patients (per-patient edge AUROC median 0.969).

#### Random Forest exploits cohort-prior memorization

All four Random Forest features (degree, betweenness, clustering coefficient, and PageRank) had a permutation importance approximately zero, even though Gini importance favored betweenness (0.457) and PageRank (0.274). This discrepancy suggests that no single feature dominates contribution to Random Forest’s predictions. Random Forest’s mean predicted scores were also correlated with how often each gene is an R1 top-10 hub across the cohort (Spearman ρ = 0.441, vs. 0.353 for PPR and 0.342 for VGAE). Random Forest also recovered 86.7% of persistent hubs, compared to VGAE predictions, which recovered 59.5%. This is further supported by held-out gene analysis. Taken together, these results suggest that Random Forest relies on a cohort-level prior of which genes tend to be central, rather than making patient-specific predictions.

Among methods that generalize, whether their predictions are dominated by recurrence-altered biology or generic primary-tumor hub biology is the question addressed by the recurrence-specificity test (Section 3.7).

### 3.3 Gene-level centrality correlation

We next asked whether the VGAE predictions recover the centrality structure of the recurrence networks. Across 258 genes appearing in both the predicted and target network of at least 3 patients, the model’s gene-averaged predicted composite centrality correlated with actual R1 centrality at Pearson r = 0.837 (Supplementary Figure 3a). At the per-patient level, the model’s centrality correlation was r = 0.639 on stable patients (n = 58) and r = 0.644 on switchers (n = 17), with no significant difference (Welch’s t-test p = 0.91; Supplementary Figure 3b). The model reproduces the cohort-wide centrality structure closely, while per-patient predictions are moderately accurate, an expected consequence of smoothing out patient-to-patient variability when averaging across patients in the cohort.

### 3.4 Persistence baseline captures most overall network structure

The persistence baseline, which uses a patient’s TP network with their R1 network, was a strong comparator. Across the same 258 geneset, it reached a gene-averaged centrality correlation of r = 0.946, higher than the VGAE’s r = 0.837 (Supplementary Figure 3a). At the patient level, persistence also outperformed the VGAE, with r = 0.804 for stable patients and r = 0.741 for switchers, compared with 0.639 and 0.644 for the model, respectively. However, this baseline performed significantly worse in switchers than in stable patients (Welch’s t-test, p = 0.026; Supplementary Figure 3b), whereas the VGAE showed no difference between the two groups (p = 0.91; Section 3.3).

This observation frames the rest of our analysis. In our data, most of a recurrence network’s topology remained the same as the patient’s primary tumor network. Whole-network metrics therefore reward methods that reproduce the primary network, even if they predict no change at recurrence. The more informative task is to highlight the emergent hubs we introduced in Section 2.10, and by design, persistence recovers none of these. The remaining Results ask whether our VGAE recovers these hubs above chance, and whether it does so using patient-specific structure, rather than relying on a cohort-level prior.

### 3.5 The model recovers emergent hubs above chance

Across the assembled cohort, our VGAE recovered emergent hubs at well above chance. At the primary metric K = 10, mean per-patient recovery under the primary (TP-excluded) definition was 29.9%, compared to a random-null mean of 5.5 ± 1.3%. (fold enrichment 5.44×, z = 19.2, empirical p < 1e-4; Supplementary Figure 4a). Recovery also exceeded the null without TP exclusion (14.3% vs. 6.0% ± 1.3%). We retested this with a null at every K ∈ {5, 10, 15, 20, 25, 30}, and recovery by our VGAE consistently exceeded the control. Fold enrichment decreases from 6.89× at K = 5 to 2.36× at K = 30 and z-scores from 13.6 and 19.6 (Supplementary Figure 4b; Supplementary Table ST6). This decrease in fold enrichment with K is expected since the random null’s recovery improves as more genes are selected. Our model recovers a non-trivial fraction of emergent hubs from primary tumor data alone, whereas persistence cannot, indicating that emergent hub identity is partly predictable from primary network structure. Though absolute recovery is modest at 29.9%, its performance should be read alongside the propagation baselines in Section 3.2.

### 3.6 Network structural recovery

To assess how well our model recovers network structure, we conducted a Louvain community analysis, which showed the model predicted communities matched the target communities with a median NMI = 0.75, compared to 0.09 in a random-null (Figure 3a). The persistence baseline reached NMI ≈ 1.0 which reflects a high degree of similarity between TP and R1 networks. Additionally, our model recovered edges in persistent inflammatory hubs (NFKB1, CD4, TGFB1, IFNG) with an F1 = 0.78 (Figure 3b). Edges in emergent-hub pathways such as ubiquitin-proteasome and ECM were recovered with a lower F1, 0.40 and 0.33 respectively, while the chaperone/stress and splicing group had too few edges to be evaluated. At the cohort level, we saw a strong correlation between predicted and observed degree centrality when averaged across the 258 genes (Pearson r = 0.820, p = 7.55 × 10^-64^, Figure 3c). Our model therefore preserves community structure and cohort-level hub topology, while also being able to recover edges between persistent hubs well, though performing not as well for edge-level predictions for emergent pathways.

**Figure 3.**
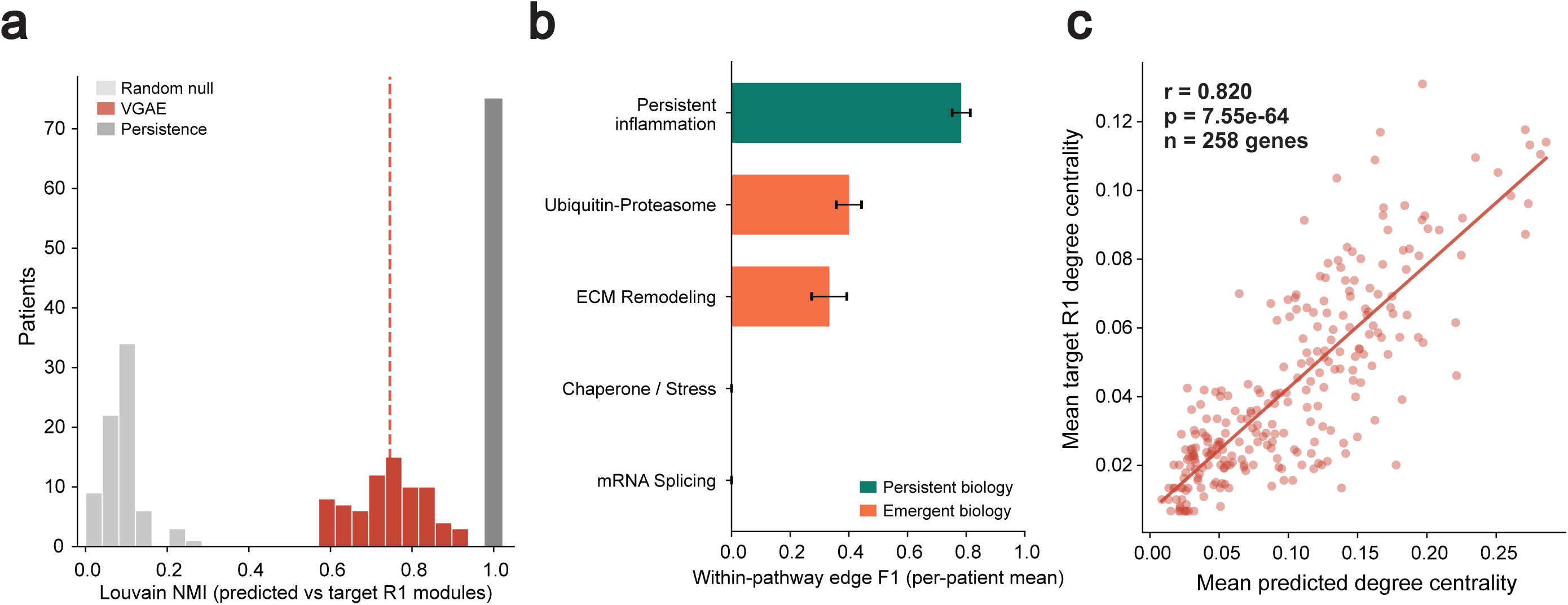
The model recovers network structure at three scales. (a) Louvain NMI between predicted and observed R1 communities for each patient (n = 75). Dashed line, VGAE median. The random null and the persistence baseline (TP network) are shown for reference. (b) Within-pathway edge F1 for persistent (teal) and emergent (orange) gene groups. Chaperone/stress and mRNA splicing had too few within-group edges to evaluate. (c) Mean predicted vs. observed R1 degree centrality for 258 genes present in at least 3 patients’ predicted and observed networks. The line is a linear fit.

### 3.7 VGAE predictions are more recurrence-specific than PPR predictions

VGAE predictions remained stable across patient subgroups (Section 3.4) and recovered more emergent hubs in patients categorized and subtype switchers than in subtype stable patients (19.9% vs. 12.6%; Supplementary Figure 4c). We next asked whether its predictions reflect biology emergent at recurrence, or already present biology in the primary tumor by comparing it with PPR, which we found to be the strongest propagation baseline among methods that generalize (VGAE, PPR, Heat Diffusion).

VGAE and PPR selected largely different genes, as the average per-patient Jaccard overlap between VGAE top-10 and PPR top-10 sets was only 0.171 (median 0.176). In the recurrence-specificity test (Figure 4a; Section 2.9), 42.1% of VGAE-unique pathways were recurrence-specific (591/1,403), compared with 26.0% of PPR-unique pathways (201/773; Fisher’s exact test, OR = 2.07, p = 3.9 × 10^-14^). The result held when the VGAE-unique set was restricted to its top 48 genes to match the PPR-unique set size (46.8%, 435/929; OR = 1.98, p = 2.1 × 10^-9^). Thus, although VGAE and PPR achieve comparable emergent hub recovery, VGAE-unique predictions are about twice as likely to reflect recurrence-specific biology.

**Figure 4.**
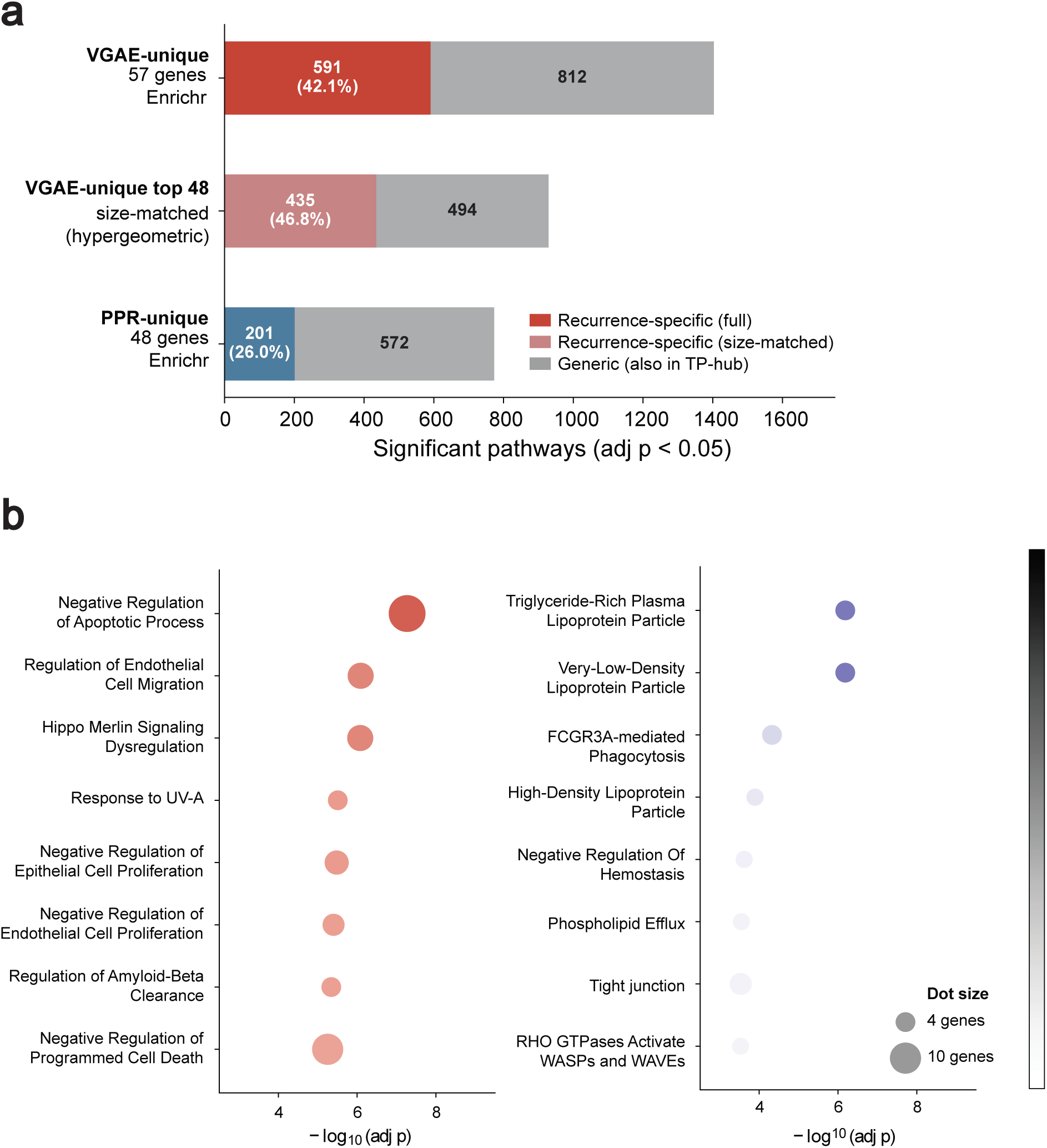
Recurrence specificity of VGAE-unique and PPR-unique predictions. (a) Significantly enriched pathways (BH-adjusted p < 0.05) for each method-unique gene set, divided into recurrence-specific pathways (colored) and generic pathways that are also enriched in the TP-hub gene set (gray). The middle bar shows the top 48 VGAE-unique genes, matched in size to the PPR-unique set. (b) The eight most significant recurrence-specific pathways for VGAE-unique (left) and PPR-unique (right) genes. Dot size indicates the number of overlapping genes.

These two methods distributed their pathways across the biological themes in significantly different proportions (χ^2^ = 38.0, df = 8, p = 7.6 × 10^-6^), though the effect was small (Cramér’s V = 0.13; Supplementary Figure 6). VGAE-unique recurrence-specific pathways centered on apoptosis resistance (BH-adjusted p = 5.4 × 10^-8^), endothelial cell migration (p = 8.1 × 10^-7^), and Hippo–Merlin signaling dysregulation (p = 8.3 × 10^-7^). PPR-unique pathways centered on lipoprotein metabolism, tight junctions, and FCGR3A-mediated phagocytosis (Figure 4b). VGAE was enriched for apoptosis/cell-death pathways (3.5×, BH p = 0.003), and PPR for proteasomal degradation (2.9×, BH p = 0.001) and cell-cycle/mitotic pathways (2.1×, BH p = 0.017). Immune, ECM, transcription, RNA processing, and chaperone themes did not differ significantly.

### 3.8 Cohort hub decomposition and case study

To illustrate a patient level example, we walk through one representative IDH-wildtype patient GLSS-HF-3050 as an illustrative example. Figure 5a shows the patient’s primary-tumor (TP), actual recurrence (R1), and model-predicted recurrence networks from left to right, using the same graph construction algorithm described in Section 2.2. NFKB1 remained a top hub in all three networks, and TGFB1 and CD4 stayed highly ranked, which aligns with the predominantly persistent status of these genes across the cohort. ECM genes (FN1, MMP2, COL1A1) rose in centrality from TP to R1, a topology feature reproduced in the model-predicted network. HSP90AA1 and HSP90AB1, classified as predominately emergent, are already central in the TP graph, though not in R1, highlighting the patient-to-patient variability across the cohort.

**Figure 5.**
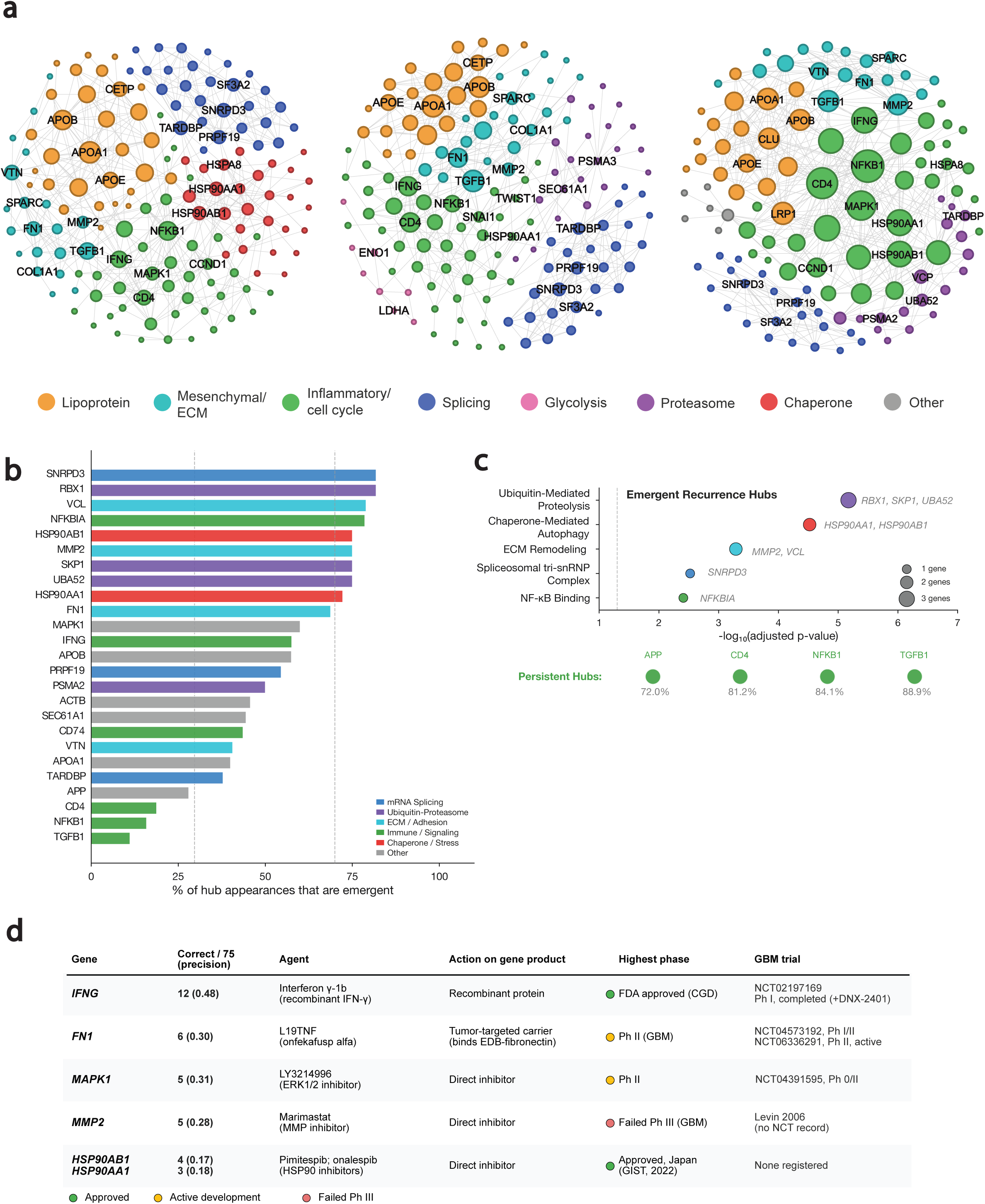
Persistent and emergent hubs across the cohort, and translational candidates. (a) From left to right, primary tumor, observed recurrence, and VGAE-predicted recurrence networks for one patient (GLSS-HF-3050). Colors indicate communities detected separately in each network and named by their dominant function. Only high-degree nodes are labeled. (b) Percentage of each gene’s hub appearances that were emergent, for the 25 genes that were hubs in at least 8 patients. Dashed lines mark the 30% and 70% classification thresholds. (c) Pathway enrichment of the nine predominantly emergent hubs (Enrichr, BH-adjusted). Dot size indicates the number of overlapping genes. Below, the four predominantly persistent hubs, with the percentage of their hub appearances that were persistent. (d) Emergent hubs correctly predicted by VGAE that are targeted by clinical-stage agents. “Correct” is the number of patients in whom the gene was both predicted and observed as an emergent hub. Precision is the fraction of that gene’s predictions that were correct.

To characterize transcriptional reorganization in the recurrent state, we classified hubs as either persistent or emergent according to Section 2.10. Across patients, genes emergent in at least 70% of their hub appearances were labeled predominantly emergent, genes persistent in at least 70% predominantly persistent, and the rest mixed, considering only genes that were hubs in at least 8 patients (about 10% of the cohort). This classified 25 hubs: 9 predominantly emergent, 12 mixed, and 4 predominantly persistent (Figure 5b; Table 2).

**Table 2.** Cohort-level emergent hub classification.

| **Gene** | **% emergent** | **Emergent (n)** | **Persistent (n)** | **Total (n)** | **Pathway category** | **Classical (n / 60)** | **Mesenchymal (n / 15)** |
|---|---|---|---|---|---|---|---|
| **Predominantly emergent (≥ 70% emergent) (n = 9 genes)** |  |  |  |  |  |  |  |
| ***RBX1*** | 81.8% | 9 | 2 | 11 | Proteasome | 7 (11.7%) | 2 (13.3%) |
| ***SNRPD3*** | 81.8% | 9 | 2 | 11 | Splicing | 9 (15.0%) | 0 (0.0%) |
| ***VCL*** | 78.9% | 15 | 4 | 19 | ECM / Adhesion | 14 (23.3%) | 1 (6.7%) |
| ***NFKBIA*** | 78.6% | 11 | 3 | 14 | Immune / Signaling | 8 (13.3%) | 3 (20.0%) |
| ***SKP1*** | 75.0% | 6 | 2 | 8 | Proteasome | 5 (8.3%) | 1 (6.7%) |
| ***MMP2*** | 75.0% | 9 | 3 | 12 | ECM / Adhesion | 5 (8.3%) | 4 (26.7%) |
| ***UBA52*** | 75.0% | 6 | 2 | 8 | Proteasome | 3 (5.0%) | 3 (20.0%) |
| ***HSP90AB1*** | 75.0% | 9 | 3 | 12 | Chaperone | 7 (11.7%) | 2 (13.3%) |
| ***HSP90AA1*** | 72.2% | 13 | 5 | 18 | Chaperone | 11 (18.3%) | 2 (13.3%) |
| **Mixed behavior (30–70% emergent) (n = 12 genes)** |  |  |  |  |  |  |  |
| ***FN1*** | 68.8% | 11 | 5 | 16 | ECM / Adhesion | 3 (5.0%) | 8 (53.3%) |
| ***MAPK1*** | 60.0% | 18 | 12 | 30 | Other | 18 (30.0%) | 0 (0.0%) |
| ***IFNG*** | 57.6% | 19 | 14 | 33 | Immune / Signaling | 13 (21.7%) | 6 (40.0%) |
| ***APOB*** | 57.5% | 23 | 17 | 40 | Other | 19 (31.7%) | 4 (26.7%) |
| ***PRPF19*** | 54.5% | 6 | 5 | 11 | Splicing | 6 (10.0%) | 0 (0.0%) |
| ***PSMA2*** | 50.0% | 10 | 10 | 20 | Proteasome | 8 (13.3%) | 2 (13.3%) |
| ***ACTB*** | 45.7% | 16 | 19 | 35 | Other | 13 (21.7%) | 3 (20.0%) |
| ***SEC61A1*** | 44.4% | 4 | 5 | 9 | Other | 3 (5.0%) | 1 (6.7%) |
| ***CD74*** | 43.6% | 17 | 22 | 39 | Immune / Signaling | 16 (26.7%) | 1 (6.7%) |
| ***VTN*** | 40.6% | 13 | 19 | 32 | ECM / Adhesion | 8 (13.3%) | 5 (33.3%) |
| ***APOA1*** | 40.0% | 16 | 24 | 40 | Other | 12 (20.0%) | 4 (26.7%) |
| ***TARDBP*** | 37.8% | 14 | 23 | 37 | Splicing | 13 (21.7%) | 1 (6.7%) |
| **Predominantly persistent (< 30% emergent) (n = 4 genes)** |  |  |  |  |  |  |  |
| ***TGFB1*** | 11.1% | 5 | 40 | 45 | Immune / Signaling | 4 (6.7%) | 1 (6.7%) |
| ***NFKB1*** | 15.9% | 10 | 53 | 63 | Immune / Signaling | 8 (13.3%) | 2 (13.3%) |
| ***CD4*** | 18.8% | 12 | 52 | 64 | Immune / Signaling | 9 (15.0%) | 3 (20.0%) |
| ***APP*** | 28.0% | 14 | 36 | 50 | Other | 13 (21.7%) | 1 (6.7%) |

Three of the four predominantly persistent hubs are inflammatory signaling genes: NFKB1 (53 of 63 hub appearances persistent, 84.1%), CD4 (52 of 64, 81.2%), and TGFB1 (40 of 45, 88.9%). The fourth, APP (36 of 50, 72.0%), is not part of this inflammatory group.

The nine predominantly emergent hubs were RBX1, SNRPD3, VCL, NFKBIA, HSP90AB1, MMP2, SKP1, UBA52, and HSP90AA1 (Figure 5b). They fall into five functional groups: ubiquitin-proteasome (RBX1, SKP1, UBA52), chaperone (HSP90AB1, HSP90AA1), ECM (VCL, MMP2), mRNA splicing (SNRPD3), and NF-κB regulation (NFKBIA). The 12 mixed hubs were FN1, MAPK1, IFNG, APOB, PRPF19, PSMA2, ACTB, SEC61A1, CD74, VTN, APOA1, and TARDBP. Notably, NFKBIA, a negative regulator of NF-κB, was predominantly emergent, whereas NFKB1 itself was predominantly persistent, which could be explained by increased feedback regulation of NF-κB signaling at recurrence. Emergent hub frequency differed by recurrence subtype for FN1 and COL1A1, both more frequent in mesenchymal than classical recurrences (BH-adjusted p < 0.05; Supplementary Table ST9).

Overall, most classified hubs were emergent or mixed (21 of 25), while a small set of inflammatory hubs persisted across most patients. This pattern is consistent with recurrence networks retaining a stable inflammatory core while reorganizing around it.

### 3.9 Emergent hubs correctly predicted by VGAE include targets of clinical-stage agents

To ask whether the model’s predictions can point to actionable biology, we screened genes that the model correctly predicted as emergent hubs for clinical-stage drug programs (Section 2.14). For each gene, we counted the patients in which the model predicted it as an emergent hub and it was observed as one at R1 (“correct”), and the fraction of the model’s predictions of that gene that were correct (precision). Six genes had at least one clinical-stage agent (Figure 5d; Supplementary Table ST10).

IFNG was the most frequently correct prediction (12 of 75 patients; precision 0.48). Recombinant interferon-γ is FDA-approved for chronic granulomatous disease. To date, it has only been tested in a completed Phase Ib trial (NCT02197169) of recurrent GBM as an adjunct to DNX-2401, an oncolytic adenovirus. FN1 was correctly predicted in 6 patients (precision 0.30). L19TNF is an investigational antibody-cytokine fusion protein that is being tested with lomustine in recurrent GBM in Phase I/II and Phase II trials (NCT04573192, NCT06336291). MAPK1 (5 patients; precision 0.31) is targeted by the ERK1/2 inhibitors ulixertinib in NF1-mutant WHO grade I/II/III gliomas (NCT05804227) and LY3214996 combined with abemaciclib in early-phase glioma trials (NCT04391595).

The remaining candidates have weaker clinical support. MMP2 (5 patients; precision 0.28) was targeted by marimastat, which did not improve survival over placebo in a randomized trial in GBM after surgery and radiotherapy^36^. HSP90AB1 and HSP90AA1 (4 and 3 patients; precision 0.17 and 0.18) are targeted by HSP90 inhibitors, including pimitespib which have approved in Japan for GIST, and onalespib, which has been shown to be capable of crossing the blood–brain barrier and showing activity with temozolomide in GBM models^37^. No HSP90 inhibitor trial has been registered for glioma.

## 4 Discussion

In this work, we framed the prediction of a patient’s recurrence protein–protein interaction network from their primary tumor as a graph reconstruction task, which to our knowledge has not been addressed before. We showed that a variational graph autoencoder can perform this task, and that it can identify genes that newly become hubs at recurrence well above chance. We also contribute a framework to evaluate models that make predictions in this space. It separates the change that is predicted from the inherited primary network and tests how well this class of models generalizes to held-out genes and patients. Together, these establish a baseline and a set of diagnostics for future work, not only limited to GBM.

Our results are best understood in light of how much of the network does not change. A patient’s primary tumor network largely remained unchanged between primary and recurrent samples. This observation is consistent with longitudinal transcriptomic studies, reporting that paired primary and recurrent GBMs are more similar to each other than to unpaired tumors^38^, and malignant-cell programs change little at recurrence, with the most consistent changes occurring in the microenvironment^39,40^. While there are important changes that occur, they are patient-specific. Transcriptional subtype shifts in 49% of IDH-wildtype patients^6^, and the same genes can move in opposite directions in different patients^41^. Whole-network metrics are therefore dominated by the conserved portion of the network and prediction tasks reward methods that reproduce the primary tumor. Additionally, some emergent hubs, particularly immune and ECM genes, may reflect changes in tissue composition rather than rewiring, since our raw data was composed of bulk-RNA profiling.

The emergent hubs we identified are consistent with known responses to treatment. Genes involved in proteostasis, including ubiquitin-proteasome components and HSP90 chaperones, have been implicated in resistance to temozolomide and radiation^42-44^. Recurrent tumors express recurrence-specific isoforms that enhance invasiveness^45^, and ECM signaling increases at recurrence alongside mesenchymal progression^40^. NFKBIA, which encodes the NF-κB inhibitor IκBα and is itself an NF-κB target, emerged while NFKB1 persisted, possibly reflecting increased NF-κB activity with negative feedback^46,47^.

Our model’s contribution lies in the emergent hubs it recovers. Personalized PageRank matched or exceeded VGAE on recovery and on held-out genes, so it is a strong baseline for this task. However, the two methods selected largely different genes. The genes unique to VGAE were about twice as likely to map to recurrence specific pathways such as apoptosis resistance^48^ and Hippo–Merlin signaling^49^, rather than pathways enriched in primary tumor hubs. Our model’s accuracy was also unchanged for subtype switcher patients, where the primary network is an unreliable guide for recurrence prediction, suggesting that VGAE is best used alongside propagation methods rather than in place of them. Our Random Forest baseline results shows that a classifier that learns which genes are usually central across the cohort performed competitively in cross-validation but fell to chance on held-out genes. Testing on held-out genes and patients, together with asking whether a method’s unique predictions are specific to the later timepoint, provides a general template for evaluating longitudinal network prediction, in GBM and beyond.

The druggability screen revealed that the most coherent candidate is FN1, a gene enriched in mesenchymal patients (Supplementary Table ST9), which rose in centrality at recurrence in our case study. L19TNF is an antibody–cytokine fusion of tumor necrosis factor (TNF) and antibody L19 that recognizes the extra domain B of fibronectin, and targets FN1^50^. Unlike most targeted agents, L19TNF uses fibronectin to deliver TNF to the tumor rather than inhibiting a protein the tumor depends on. Its anti-neoplastic effect therefore depends on whether fibronectin is present, which predicted FN1 centrality may help indicate. This is consistent with the largely stromal origin of the ECM signal at recurrence^40^. Because bulk RNA-seq measures FN1 at the gene level and this hypothesis would need to be tested with isoform-specific measurements. L19TNF in combination with lomustine, showed objective responses in 3 of 5 patients with recurrent GBM^51^. In a Phase I study of newly diagnosed GBM, L19TNF combined with temozolomide-based chemoradiation also showed promising earlier survival^52^. The investigational agent is being evaluated in an ongoing Phase II trial in recurrent GBM (NCT06336291).

MAPK1 is targeted by ERK inhibitors in early-phase glioma trials that already select patients by MAPK pathway activation^53^, and comparing outcomes to MAPK1 centrality prediction at recurrence could provide more information about potential treatment benefit at enrollment. IFNG was the most frequently correct prediction across our cohort, but its centrality more likely reflects immune infiltration than a tumor-cell target. Other identified candidates did not fare as well, and show the limits to using topology as rationale for clinical therapy development. Marimastat targeted MMP2 but did not improve survival in GBM^36^ and the proteasome inhibitor marizomib evaluated by the Phase III MIRAGE trial showed no benefit to survival^54^, while HSP90 inhibitors has preclinical support^37^ but no registered glioma trial. These candidates are hypotheses for patient selection within existing trials, not proposals for new therapies. Additionally, network centrality indicates topological importance only and does not specify whether a gene product should be inhibited, supplemented, or used as a target for delivery.

There are also a number of limitations associated with our model and study. Our cohort is moderate in size and drawn largely from one consortium without an external validation cohort. We also are limited to patients who survived to a second resection with tissue available at both timepoints, which may bias it toward more favorable cases^6^. Networks were built on the STRING interactome, containing known interactions which were further reduced to high confidence interactions. Additionally, the 150-node cap, top-10 hub definition, and 70% classification threshold were chosen arbitrarily rather than derived. Network structural metrics used in evaluating our model like module recovery, within-pathway edge F1 and cohort centrality preservation are computable only for graph-producing methods (VGAE and the persistence baseline), so they characterize VGAE’s network output without head-to-head benchmarking. In absolute terms, emergent hub recovery is modest, so most emergent hubs for any given patient are not predicted, and the model does not outperform propagation methods on recovery. Edge recovery was weaker within emergent pathways than within persistent ones. Statistically, the pathway-level tests treat overlapping pathways as independent, which likely overstates significance. Druggability annotations were curated manually and reflect trial status at the time of analysis. Each candidate is supported by a small number of patients, and no functional validation was performed.

These limitations suggest several next steps. Including additional molecular and genomic features into the networks such as copy number, methylation, and mutation status in addition to expression alongside expression may add a new patient specific dimension that isn’t visible in transcriptional data alone. Multi-task extensions that jointly predict the recurrence network and clinical outcomes like time to recurrence or subtype transition could contextualize network changes with patient trajectories. Pretraining on the larger set of unpaired primary tumor profiles may improve performance given the limited number of paired samples, and extending the framework to later recurrences would test whether the same changes continue over time. Combining VGAE with other propagation methods, which we have shown to identify largely different genes, could recover more emergent hubs than either method alone and with greater precision. Beyond the model, validation with an external paired cohort would test whether our model can generalize to patients outside of GLASS. Additionally, networks derived from single-cell or deconvolved data would separate tumor-cell rewiring from changes in tissue composition, improving our model’s ability to discover new targets and translation potential. For FN1, a retrospective analysis of whether predicted FN1 centrality, or EDB-fibronectin staining, is associated with response in L19TNF trial cohorts would be the most direct test of the translational hypothesis.

## 5 Conclusion

This work frames the prediction of a patient’s recurrence protein–protein interaction network from their primary tumor as a graph reconstruction task. We also present a variational graph autoencoder model that identifies emergent hubs at recurrence well above chance, generalizing well to held-out patients and genes. It performs comparably to other network propagation methods but selects largely different genes, where our model outputs are more closely linked to recurrence-specific biology. Because most of a recurrence network is inherited from the primary tumor, these results also show that evaluating these predictive models requires separating real change from conserved structure. The held-out and recurrence-specificity tests we introduce offer one way to do so in other longitudinal prediction tasks. Among the predicted emergent hubs, FN1 suggests a testable hypothesis for selecting patients for the fibronectin-targeted agent L19TNF. The framework is a tool for generating hypotheses about how tumor networks change under treatment, and its predictions will require external and functional validation.

