## Supplementary figures and images for "Patient-specific prediction of glioblastoma recurrence networks with a variational graph autoencoder"

### Supplementary Figure1

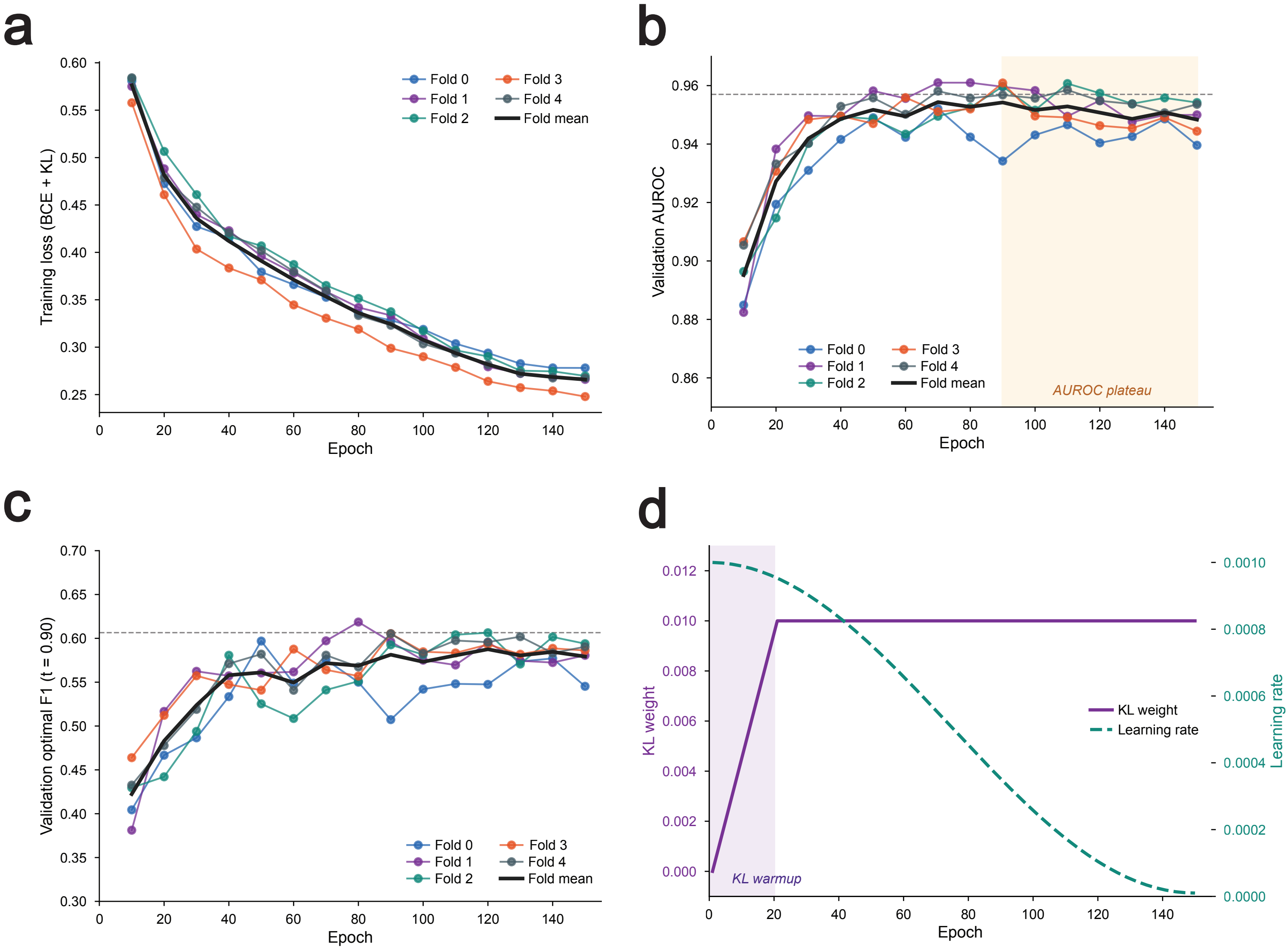


a
Training loss (BCE + KL)
0.60
0.55
0.50
0.45
0.40
0.35
0.30
0.25
0
20
40
60
80
100
120
140
Epoch
Fold 0
Fold 1
Fold 2
Fold 3
Fold 4
Fold mean

b
Validation AUROC
0.96
0.94
0.92
0.90
0.88
0.86
0
20
40
60
80
100
120
140
Epoch
Fold 0
Fold 1
Fold 2
Fold 3
Fold 4
Fold mean
AUROC plateau

c
Validation optimal F1 (t = 0.90)
0.70
0.65
0.60
0.55
0.50
0.45
0.40
0.35
0.30
0
20
40
60
80
100
120
140
Epoch
Fold 0
Fold 1
Fold 2
Fold 3
Fold 4
Fold mean

d
KL weight
0.012
0.010
0.008
0.006
0.004
0.002
0.000
Learning rate
0.0010
0.0008
0.0006
0.0004
0.0002
0.0000
0
20
40
60
80
100
120
140
Epoch
KL weight
Learning rate
KL warmup

### Supplementary Figure2

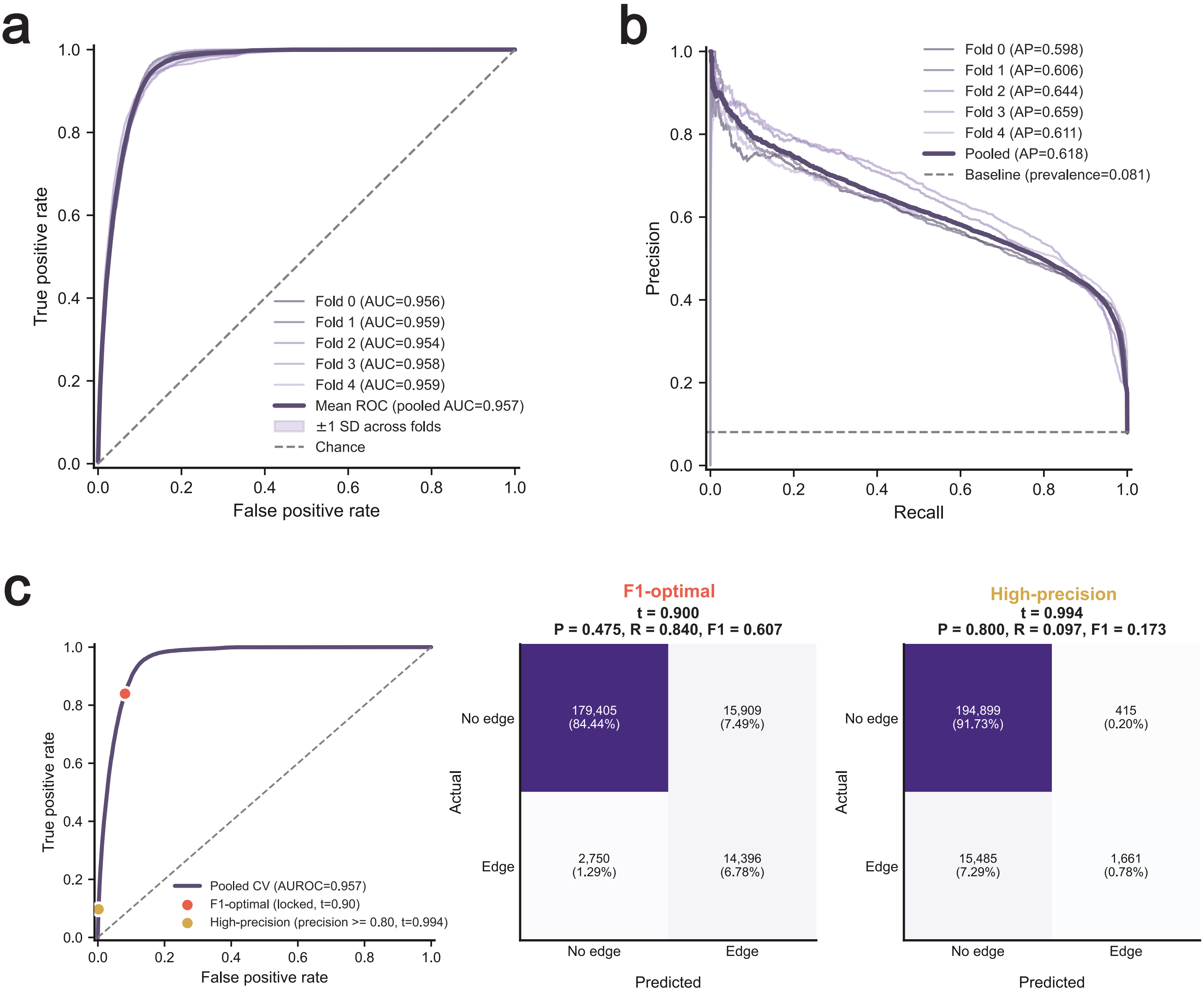


a
True positive rate
False positive rate
0.0 0.2 0.4 0.6 0.8 1.0
0.0 0.2 0.4 0.6 0.8 1.0
Fold 0 (AUC=0.956)
Fold 1 (AUC=0.959)
Fold 2 (AUC=0.954)
Fold 3 (AUC=0.958)
Fold 4 (AUC=0.959)
Mean ROC (pooled AUC=0.957)
±1 SD across folds
Chance
b
Precision
Recall
0.0 0.2 0.4 0.6 0.8 1.0
0.0 0.2 0.4 0.6 0.8 1.0
Fold 0 (AP=0.598)
Fold 1 (AP=0.606)
Fold 2 (AP=0.644)
Fold 3 (AP=0.659)
Fold 4 (AP=0.611)
Pooled (AP=0.618)
Baseline (prevalence=0.081)
c
True positive rate
False positive rate
0.0 0.2 0.4 0.6 0.8 1.0
0.0 0.2 0.4 0.6 0.8 1.0
Pooled CV (AUROC=0.957)
F1-optimal (locked, t=0.90)
High-precision (precision >= 0.80, t=0.994)
F1-optimal
t = 0.900
P = 0.475, R = 0.840, F1 = 0.607
Actual
No edge
179,405 (84.44%)
15,909 (7.49%)
Edge
2,750 (1.29%)
14,396 (6.78%)
No edge
Edge
Predicted
High-precision
t = 0.994
P = 0.800, R = 0.097, F1 = 0.173
Actual
No edge
194,899 (91.73%)
415 (0.20%)
Edge
15,485 (7.29%)
1,661 (0.78%)
No edge
Edge
Predicted

### Supplementary Figure3

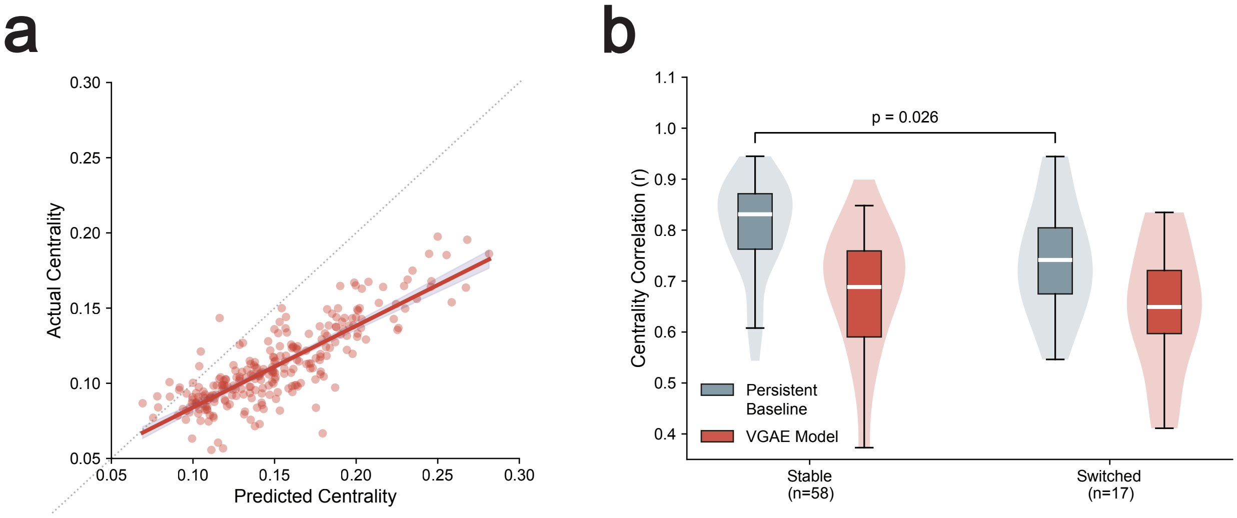

a
Actual Centrality
0.30
0.25
0.20
0.15
0.10
0.05
0.05
0.10
0.15
0.20
0.25
0.30
Predicted Centrality
b
Centrality Correlation (r)
1.1
1.0
0.9
0.8
0.7
0.6
0.5
0.4
p = 0.026
Persistent Baseline
VGAE Model
Stable (n=58)
Switched (n=17)

### Supplementary Figure4

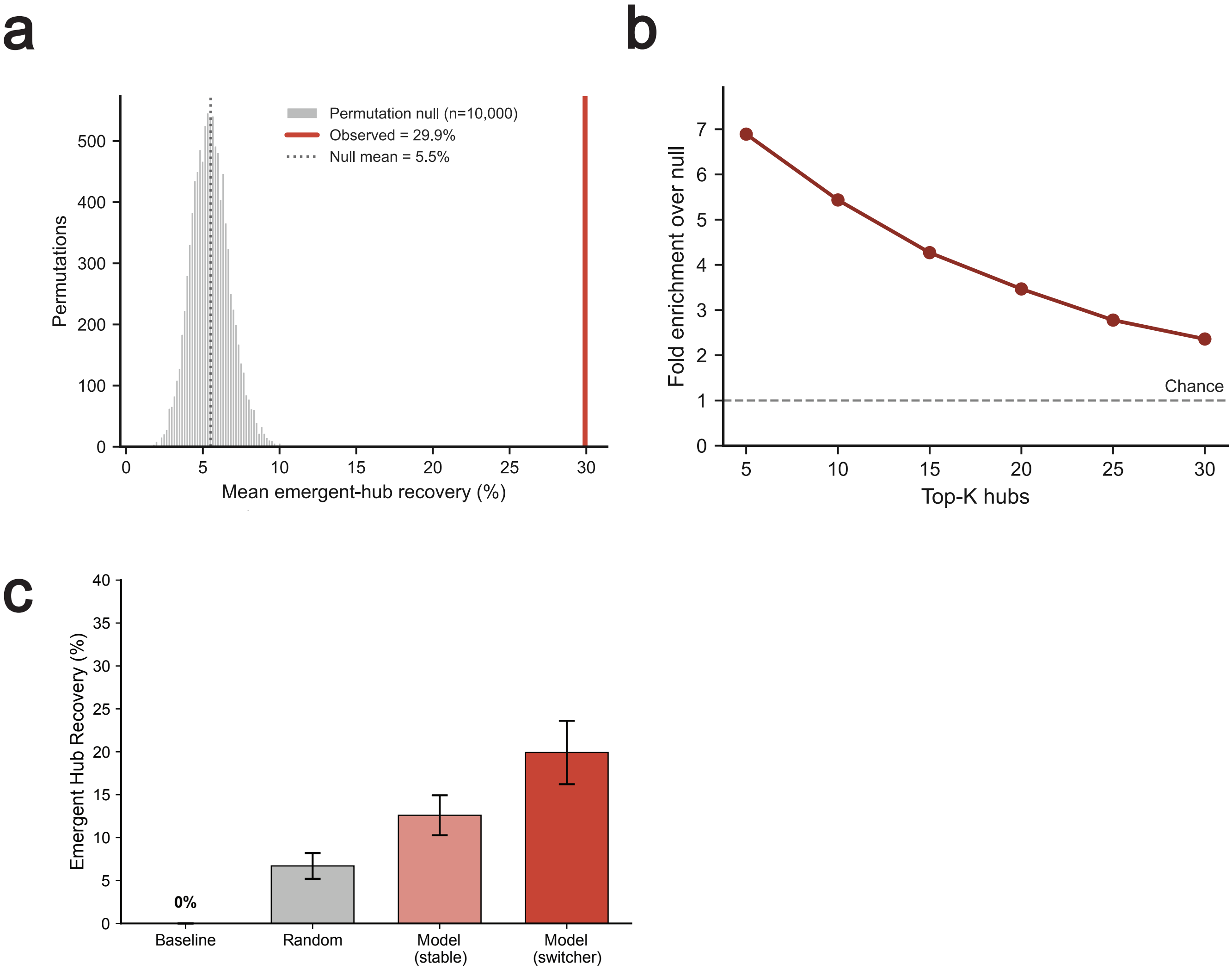

a
Permutations
0
100
200
300
400
500
0
5
10
15
20
25
30
Mean emergent-hub recovery (%)
Permutation null (n=10,000)
Observed = 29.9%
Null mean = 5.5%
b
Fold enrichment over null
0
1
2
3
4
5
6
7
5
10
15
20
25
30
Top-K hubs
Chance
c
Emergent Hub Recovery (%)
0
5
10
15
20
25
30
35
40
0%
Baseline
Random
Model (stable)
Model (switcher)

### Supplementary Figure5

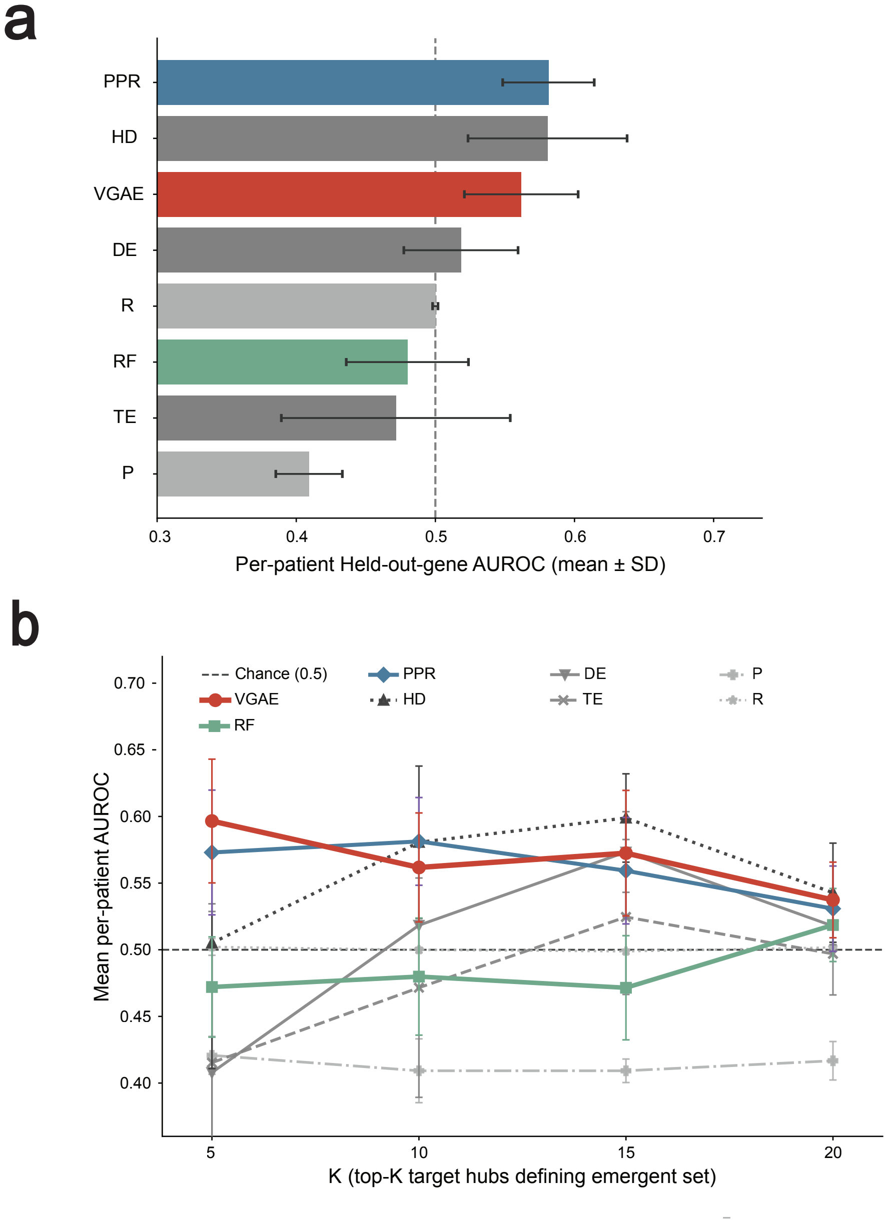

a
PPR
HD
VGAE
DE
R
RF
TE
P
0.3
0.4
0.5
0.6
0.7
Per-patient Held-out-gene AUROC (mean ± SD)
b
Mean per-patient AUROC
0.70
0.65
0.60
0.55
0.50
0.45
0.40
Chance (0.5)
VGAE
RF
PPR
HD
DE
TE
P
R
5
10
15
20
K (top-K target hubs defining emergent set)
