## Supplementary Figure Legends for "Patient-specific prediction of glioblastoma recurrence networks with a variational graph autoencoder"

***Supplementary Figure 1. Training dynamics across cross-validation folds.*** (a) Training loss (reconstruction + KL), (b) validation AUROC and (c) validation F1 at t = 0.90, by epoch for each fold and the fold mean. (d) KL weight warm-up and cosine learning-rate schedule.

***Supplementary Figure 2. Per-fold edge prediction and threshold selection.*** (a) ROC and (b) precision–recall curves for each fold and pooled across folds. (c) Pooled ROC with two operating points, and confusion matrices at the F1-optimal (t = 0.90) and high-precision (t = 0.994) thresholds.

***Supplementary Figure 3. Centrality agreement with observed recurrence networks.*** (a) Gene-averaged predicted vs. observed R1 composite centrality (258 genes). (b) Per-patient centrality correlation for the persistence baseline and VGAE in subtype-stable (n = 58) and switcher (n = 17) patients.

***Supplementary Figure 4. Emergent hub recovery relative to null.*** (a) Observed VGAE recovery at K = 10 vs. a permutation null (10,000 permutations). (b) Fold enrichment over the null across K. (c) Emergent hub recovery for the persistence baseline, random null, and VGAE in stable and switcher patients.

***Supplementary Figure 5. Generalization to held-out genes.*** (a) Per-patient AUROC on held-out genes at K = 10 for each method (mean ± SD across five splits). (b) Mean held-out-gene AUROC across K. Abbreviations as in Figure 2.
